# fourCprimeR automates 4C-seq primer and restriction enzyme pair design for efficient multi-viewpoint experiments

**DOI:** 10.64898/2026.12.11.773467

**Authors:** Ameen Haj-Yahia, Tasneem Abu Goush, Merav Hecht, Yotam Drier

## Abstract

Circular chromosome conformation capture with sequencing (4C-seq) has become a standard way to map the contacts of a chosen genomic viewpoint, but planning it is slow. Each region needs restriction-site analysis and inverse PCR primer design for every candidate enzyme pair, and the pre-computed primer tables cover only part of the fragments, six enzyme pairs and older genome assemblies. We present fourCprimeR, an R/Bioconductor package that designs 4C-seq primers for many regions at once on any genome. It digests the genome in silico, designs reading and non-reading primers with Primer3 under published design rules, can check that each primer’s 3′ end is unique in the genome, picks the enzyme pair that lets one 4C template serve the most viewpoints, and writes ready-to-order oligos. Of the 11,695 human RefSeq promoters that the previous tables leave without a viewpoint within 1 kb, fourCprimeR covers 94%, most (89%) with the classic reading primer ending at the first restriction site. One fourCprimeR template can serve 98% of gene pairs and 93% of gene triples, against 62% and 30% with database primers. At 29 of 36 viewpoints from published 4C-seq studies, fourCprimeR’s top-ranked reading primer overlaps the published one. We sequenced 4C-seq libraries from melanoma cells at three viewpoints. At matched depth, fourCprimeR primers captured 3.1 times more fragment ends near the viewpoint than database primers at *EPOR*, 29% more at *TP53I3* and a similar number at *FGFR4*. fourCprimeR makes multi-viewpoint 4C-seq design fast and reproducible for any assembly.

## Introduction

Circular chromosome conformation capture with sequencing (4C-seq) profiles every genomic region that contacts one chosen viewpoint. Cross-linked chromatin is digested with a first restriction enzyme (RE1), ligated, digested with a second enzyme (RE2) and ligated again into small circles. An inverse PCR then amplifies, from the viewpoint fragment, the captured DNA ligated to it (Splinter et al. 2012; van de Werken et al. 2012; Krijger et al. 2020).

The PCR uses two viewpoint-specific primers. The reading primer sits next to the RE1 site and points out through it. Its tail matches the Illumina Read 1 adapter, so every read starts with the viewpoint and continues into the captured fragment. The non-reading primer sits next to the RE2 site and points out through RE2. Good designs keep the reading primer within about 35 bp of RE1, the non-reading primer within about 50 bp of RE2, and use non-blind fragment ends longer than about 200 bp (Krijger et al. 2020).

Planning a 4C-seq experiment is therefore laborious. For each region of interest (ROI) one must find RE sites nearby, list candidate fragment ends, extract their sequences and design primers on each, and repeat this for every enzyme pair. Studies that profile several viewpoints multiply that work. They also gain from choosing one enzyme pair that suits all viewpoints, because the 4C template is the costly, cell-hungry step and one template can then feed several PCRs.

The de Laat and Tanay labs released pre-computed primer tables (4cseq_primer_db) for human and mouse (van de Werken et al. 2012). The resource has been successfully used in multiple studies, but has three limitations. Its reading primer is fixed as the 20 nt ending at the RE1 site, whatever its melting temperature. It covers only part of the fragments for six RE1–RE2 pairs. And it covers only the hg19 and mm9 assemblies, so it serves neither current assemblies nor other organisms. The 4Cpd web portal from the Nobrega lab (https://mnlab.uchicago.edu/4Cpd/) designs primers on demand for 13 assemblies, including hg38 and mm10, with any combination of six enzymes (DpnII, Csp6I, NlaIII, EcoRI, HindIII and BglII). It does not offer BfaI, so it lacks three of the database’s six enzyme pairs. It keeps the same reading-primer rule: it sets the reading primer to the last 18–23 nt of the fragment, ending in the full RE1 site, and passes it to Primer3 as fixed, so Primer3 chooses only the non-reading primer. The only freedom is length: 4Cpd adds one base at a time until a primer pair passes. Neither resource lets the reading primer stop short of RE1, and both design one viewpoint at a time, without choosing an enzyme pair that serves several viewpoints from one template.

Here we present fourCprimeR, an R/Bioconductor package that automates the whole design for many ROIs at once. It works on any genome. It chooses the enzyme pair that covers the most viewpoints, and it writes the exact oligos to order. We compare it genome-wide with 4cseq_primer_db at every RefSeq promoter, validate it against primers used in four published 4C-seq studies, and test it experimentally against 4cseq_primer_db primers in melanoma cells.

## Results

### fourCprimeR designs primers and chooses one enzyme pair for many viewpoints

We implemented fourCprimeR as an R/Bioconductor package that needs only a table of ROIs and a genome. It runs interactively in R or through a command-line script, which takes the distance, Tm, enzyme-pair, reading-primer and uniqueness-check settings as options. A web app, distributed as a Docker image, runs the same design in a browser without installing R or primer3 (Methods). Because both can run locally, the method stays available regardless of changes to any website. The design proceeds in five steps (Figure 1), of which steps 2–4 are repeated for every candidate enzyme pair:

**Figure 1.**
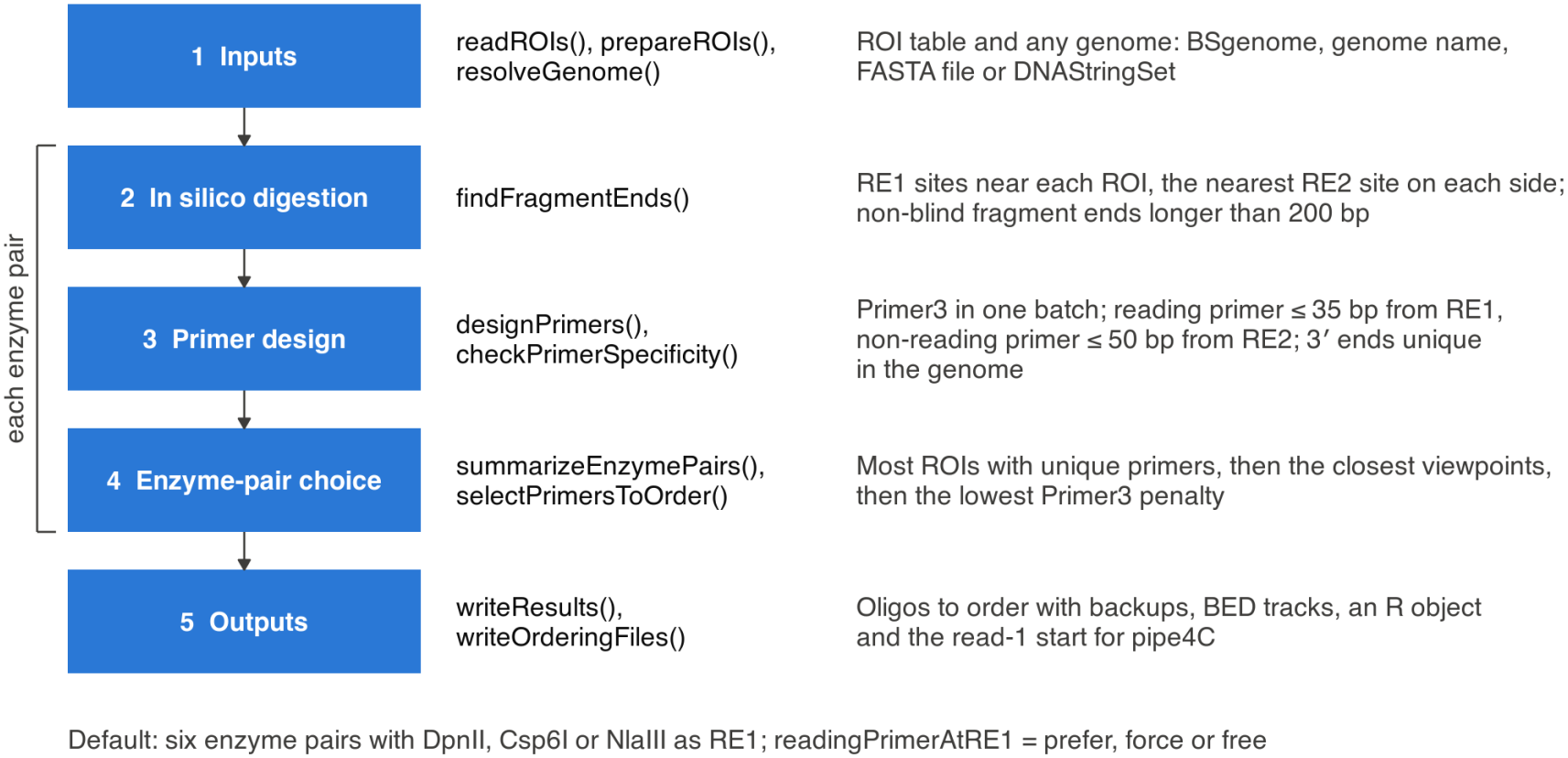
fourCprimeR workflow. The five steps and the package functions that run each. Steps 2–4 are repeated for every candidate enzyme pair, and a user option sets where the reading primer may end (Methods).

1. **Inputs**. Each ROI is a name, a coordinate or interval, and optionally its own search distance (default 1 kb), given as a table or a BED file. The genome can be a BSgenome package or object, a short name (e.g. hg38), a FASTA file or a DNAStringSet, so any organism with an assembly is supported.
2. **In silico digestion**. Around each ROI, every RE1 site is paired with the nearest RE2 site on each side that lies before the next RE1 site. Each pair defines a non-blind fragment end. Fragment ends of 200 bp or less are dropped. The rest are ranked by distance to the ROI. Six enzyme pairs are tested by default (DpnII, Csp6I or NlaIII as RE1, with BfaI, Csp6I or DpnII as RE2), and users can add any others, by recognition sequence or by name for 14 common enzymes.
3. **Primer design**. All fragment ends go to Primer3 (Untergasser et al. 2012) in one batch, each as the 4C circle joins it, so that every Primer3 check applies to the oligos that are ordered. The reading primer must lie within 35 bp of RE1 and the non-reading primer within 50 bp of RE2. In the default `prefer` mode, the reading primer ends with the whole RE1 site, the classic design, wherever such a primer meets every constraint, and may otherwise stop short of RE1; a force mode, for short reads, keeps only RE1-ending primers, and a free mode does not prefer them. Both primers get Illumina TruSeq adapter tails. An optional check counts genome-wide exact matches of each primer’s 3′ end, ranks pairs that are not unique last and redesigns fragment ends that have none (Methods).
4. **Enzyme pair choice**. A table shows which enzyme pairs yield primers for which ROIs. The pair chosen covers the most ROIs with primer pairs unique in the genome (when the uniqueness check is on), then the most ROIs; ties go to the smallest total viewpoint-to-ROI distance, then the smallest total Primer3 penalty. For each ROI the closest fragment end and its best primer pair are chosen, with two ranked backups. If the chosen pair has no primers for an ROI, the output lists the other enzyme pairs that do. The primers for the next-ranked enzyme pair are listed as well, as a second template to fall back on.
5. **Outputs**. An R object with all designs, BED files of primers and fragment ends for genome browsers, and an ordering sheet. The sheet gives each oligo 5′→3′ with its tail, Tm and genomic position, and the expected start of read 1 (the reading primer through RE1) for demultiplexing and pipe4C.

The default design parameters follow published 4C-seq rules (Splinter et al. 2012; Krijger et al. 2020), and all can be changed (Table 1; Methods).

**Table 1.** Default design parameters of fourCprimeR. The search window is the largest distance allowed between an ROI and its viewpoint fragment end. The reading and non-reading primer windows are measured from the RE1 and RE2 ends of the fragment end, and the whole primer must lie inside its window. Tm is computed by Primer3 under the conditions given in Methods. Primer3 settings not listed are Primer3’s defaults, except a maximum hairpin Tm of 40 °C, mononucleotide runs of at most 4 nt, a maximum 3′ end stability of 9 and a minimum spacing of 3 bp between the 3′ ends of returned primers. All parameters can be changed.

| Parameter | Default |
|---|---|
| Search window around ROI | 1 kb |
| Minimum fragment-end length | 200 bp |
| Reading primer to RE1 | ≤ 35 bp |
| Non-reading primer to RE2 | ≤ 50 bp |
| Primer Tm min / opt / max | 50 / 55 / 65 °C |
| Max Tm difference in a pair | 5 °C |
| Primer length | 18–23 nt (opt. 20) |
| GC content | 30–70% |
| Pairs returned per fragment end | 5 |

### fourCprimeR covers nearly every promoter genome-wide

To compare coverage genome-wide, we focused on gene promoters, among the most studied regulatory elements. 4cseq_primer_db leaves more than a quarter of human promoters without a viewpoint. Of 40,626 distinct RefSeq promoters (TSSs, hg19), 11,695 (28.8%) have no database primer pair whose fragment end lies within 1 kb, and 7,281 genes (25.8% of RefSeq genes) have none at any of their promoters. With default settings and the same six enzyme pairs, fourCprimeR designed primers within 1 kb of 11,036 of these promoters (94.4%) and for 6,931 of the uncovered genes (95.2%), so 98.4% of promoters are covered by one source or the other (Figure 2A).

**Figure 2.**
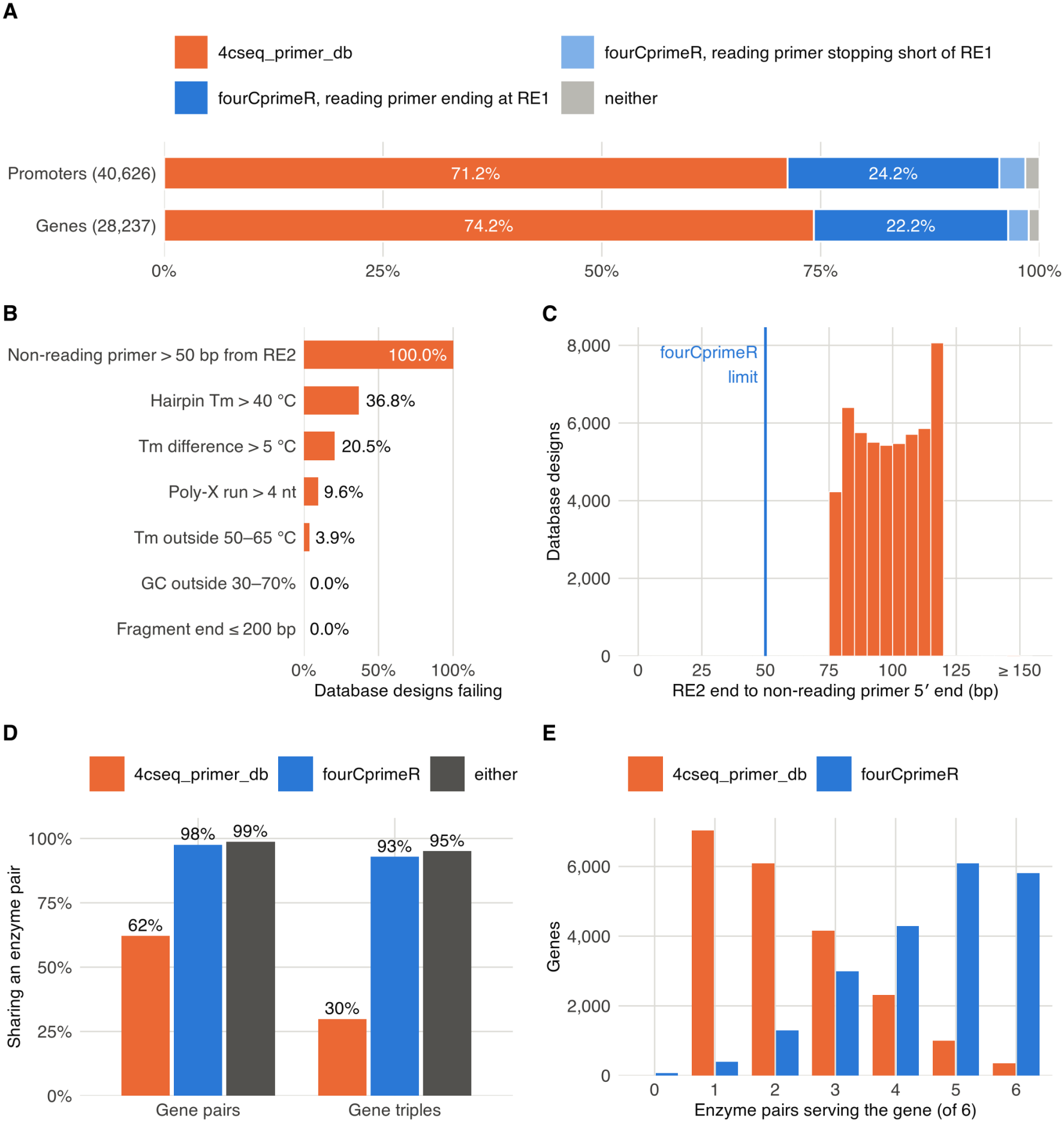
Genome-wide comparison of fourCprimeR and 4cseq_primer_db at RefSeq promoters (hg19). (A) Promoters (TSSs) and genes with a primer pair whose fragment end lies within 1 kb of the promoter: covered by the database (orange) or, where the database has none, by fourCprimeR with a reading primer ending at RE1 (dark blue) or only with one stopping short of RE1 (light blue); grey, neither. A gene counts as covered if any of its promoters is. (B) Share of the 52,439 database designs within 1 kb of a promoter that fail each fourCprimeR default. (C) Distance from the RE2 end to the 5′ end of the database non-reading primer, the measure fourCprimeR’s 50 bp limit (line) applies to; distances of 150 bp or more are pooled. (D) Gene pairs and triples whose genes share an enzyme pair, so that one 4C template can serve them all, with database primers, fourCprimeR primers or either. (E) Number of the six default enzyme pairs that serve each of the 20,956 genes with a database primer pair, in the database and with fourCprimeR.

This comparison favors the database, because its designs are counted as published, under its own looser rules, while fourCprimeR was held to its stricter defaults: none of the 52,439 database designs within 1 kb of a promoter meets all of them (Figure 2B). They fail mainly for three reasons:

- **Non-reading primer position**. fourCprimeR requires the whole non-reading primer to lie within 50 bp of the RE2 end, following Krijger et al. (2020). Measured the same way, from the RE2 end to the primer’s 5′ end, the published primers of the four studies analyzed below lie a median 39 bp away (23 of 35 within 50 bp), and database primers 79–430 bp away (median 100 bp; Figure 2C), so every database design falls outside this window.
- **Hairpins**. fourCprimeR limits hairpin stability to 40 °C, 10 °C below its minimum primer Tm. Of the database designs, 37% exceed it, about equally often in the reading primer (22%) and the non-reading primer (20%).
- **Melting temperature**. fourCprimeR allows the two primers’ Tm to differ by at most 5 °C, which 21% of database designs exceed. Because the database fixes the reading primer at 20 nt, its Tm ranges from 47 to 64 °C, and 4% fall below fourCprimeR’s 50 °C minimum.

Leaving the non-reading window aside, 42% of database designs pass every Primer3 limit (Tm, Tm difference, hairpin, mononucleotide run; 10% have a mononucleotide run longer than 4 nt, and none fall outside 30–70% GC); held to these limits, the database would leave 22,828 promoters (56.2%) without a viewpoint instead of 11,695. The 200 bp minimum fragment-end length rejects none, because every database fragment end is at least 300 bp long. Because fourCprimeR can move both primers and change their length, these stricter rules rarely leave a promoter uncovered.

fourCprimeR’s gain comes from fragment ends the database does not list, not from different primers on the same ends. Of the 9,827 promoters that only fourCprimeR covers with a reading primer ending at RE1, just one has a fourCprimeR fragment end that is also in the database (both sites within 10 bp), and only 319 (3.2%) use an RE1 site that any database fragment end of that enzyme pair uses. At 2,945 of them (30.0%), no fourCprimeR primer pair has both primers unique in hg19 by full-length exact match.

### One template for the promoters of several genes

Genome-wide, fourCprimeR primers let one 4C template serve far more combinations of genes than database primers. Even when the analysis is limited to genes whose promoters 4cseq_primer_db covers, fourCprimeR serves 98% of gene pairs and 93% of gene triples, against 62% and 30% (Figure 2D; Supplemental Table S1). We took every RefSeq gene (hg19) with a 4cseq_primer_db primer pair whose fragment end lies within 1 kb of one of its promoters, 20,956 genes in all, and asked which of the six enzyme pairs serve each gene. A set of genes can share a template if one enzyme pair serves all of them. Most genes are served by only one or two enzyme pairs in the database (13,128 of 20,956; Figure 2E), so 38% of gene pairs and 70% of gene triples have no enzyme pair in common. We ran fourCprimeR with default settings and the same six enzyme pairs on the promoters of all 20,956 genes. It designed primers for 20,880 of them (99.6%), and most got four or more enzyme pairs (16,187). Of the 48,073 gene–enzyme pair combinations served by the database, 1,905 (4.0%) had no fourCprimeR primer pair, which is why combining both sources rescues slightly more gene sets than fourCprimeR alone.

### fourCprimeR recovers experimentally used viewpoints and primers

At 29 of 36 viewpoints from four published 4C-seq studies, fourCprimeR’s top-ranked reading primer overlapped the published reading primer by 15 nt or more, and at 4 of them it was identical (van den Boogaard et al. 2014; Yang et al. 2016; D’haene et al. 2019; Ghorbani et al. 2024; Supplemental Table S2). fourCprimeR was run with each published reading primer as the ROI, so the comparison tests primer design on the published fragment end, not the choice of fragment end; it designed primers for 34 of the 36 viewpoints. All six *SCN10A* reading primers are identical to 4cseq_primer_db entries (van de Werken et al. 2012), so for these viewpoints the comparison partly tests agreement with the database design. In the other three studies the few reading primers identical to database entries (4 of 33) are expected by chance, because a 20 nt reading primer ending at the RE1 site is fully determined by that site.

Where the designs differ, the published primers usually break a design rule. Checked with Primer3 under fourCprimeR’s default limits (Table 1), 17 of the 34 published primer pairs fail at least one: a hairpin Tm above 40 °C (9 pairs), a Tm difference above 5 °C (9), a reading primer Tm below 50 °C (6), GC content outside 30–70% (2) or a mononucleotide run longer than 4 nt (2). All 34 top-ranked fourCprimeR pairs pass every limit. Their reading primers span a narrower Tm range (50.1–57.7 °C, against 46.7–64.2 °C), the median Tm difference within a pair is 0.9 °C (3.3 °C for published pairs), and the median Primer3 pair penalty is 2.7 (against 6.7 for published pairs). At four of the five viewpoints where the top-ranked fourCprimeR reading primer overlaps the published one by less than 15 nt, the published reading primer fails the hairpin, GC or mononucleotide-run limit; at the fifth the top-ranked primer overlaps it by 14 nt and a lower-ranked one by 17 nt. Of the two viewpoints without a design (named as in the original studies), the published reading primer at the *CFTR* −20.9 kb viewpoint fails the GC and hairpin limits, and the one at the *MEF2C* recipVP1 viewpoint ends 20 nt before the RE1 site, so it reaches beyond the 35 bp window, within which no primer meets the GC and Tm limits. Under Primer3 limits relaxed just enough for every published pair to pass (Methods), fourCprimeR designed primers at all 36 viewpoints, and its top-ranked reading primer overlapped the published one by 15 nt or more at 33, so the remaining differences come from its stricter defaults, not from where it places primers. All these published primers yielded 4C-seq data, so the limits mark designs that are more robust by Primer3’s criteria, not primers that fail.

### fourCprimeR and 4cseq_primer_db primers in melanoma 4C-seq

We sequenced 4C-seq libraries made with fourCprimeR primers at three viewpoints (*EPOR, FGFR4, TP53I3*) in two melanoma cell lines (526mel and 888mel), in two replicates each: 12 libraries, 4 per viewpoint. From one of these templates (526mel replicate 1) we also made libraries with the database primers at *EPOR, FGFR4* and *TP53I3*. All libraries were analyzed with pipe4C (Krijger et al. 2020; Figure 3). The reading primers differ in characteristic ways (Table 2; all primer pairs are in Supplemental Table S3).

**Figure 3.**
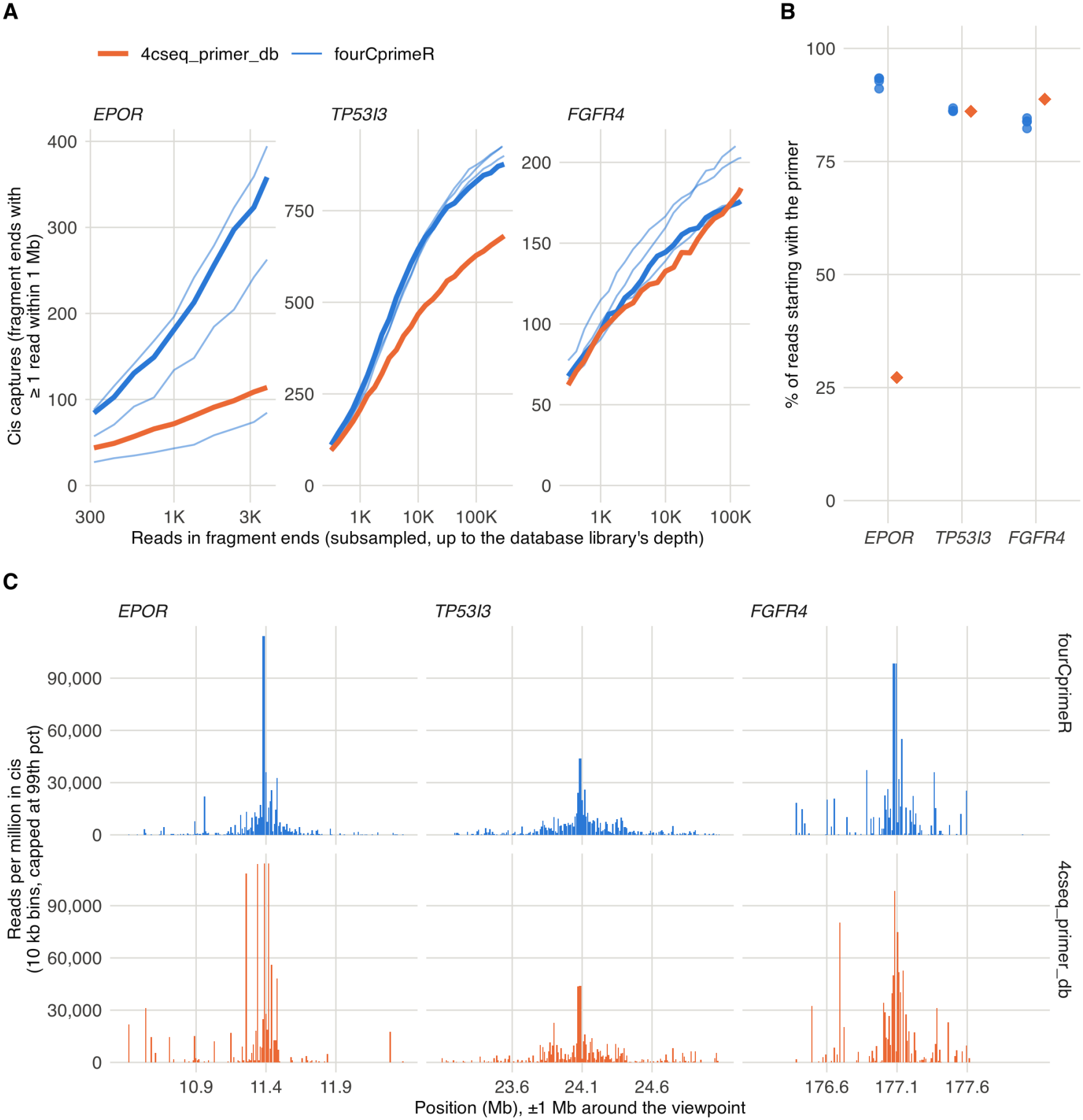
fourCprimeR and 4cseq_primer_db primers on melanoma 4C templates. (A) Cis captures (fragment ends with at least one read within 1 Mb of the viewpoint) after subsampling each library to increasing depth, up to the depth of the database library, or the library’s own depth if lower. Thin blue lines are the other fourCprimeR libraries (two cell lines, two replicates). Thick lines are the shared template (526mel, replicate 1): blue for fourCprimeR primers, orange for the database primer. (B) Percentage of raw reads that start with the reading primer. Circles are fourCprimeR libraries and diamonds the database libraries. (C) Contact profiles from the shared template: reads per million in cis, in 10 kb bins within 1 Mb of each viewpoint, for fourCprimeR (top) and database (bottom) primers. Bins above the 99th percentile are capped. The database *EPOR* viewpoint lies on a different fragment end, about 570 bp from the fourCprimeR one.

**Table 2.**
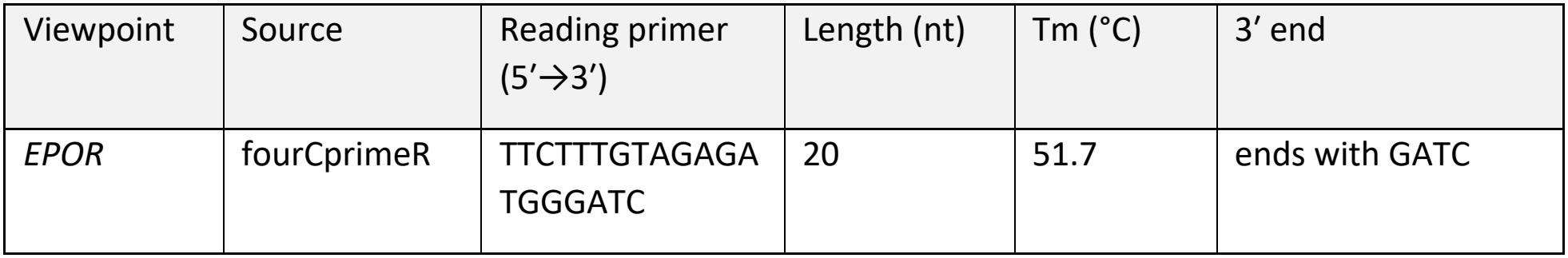
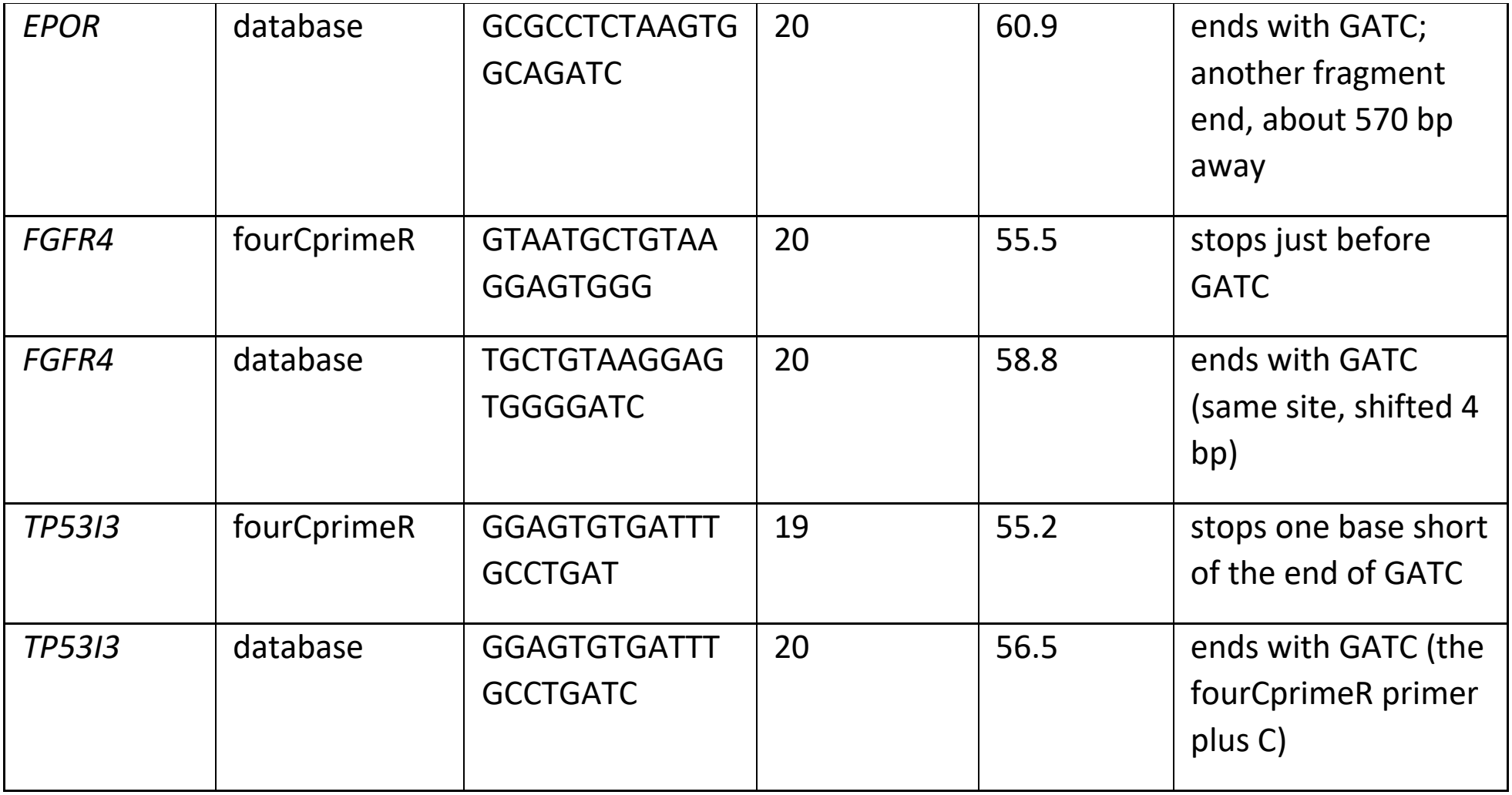
Reading primers of the sequenced 4C-seq libraries. For each viewpoint, the fourCprimeR primer (used in all four libraries at that viewpoint) and the 4cseq_primer_db primer (database; used on the shared template, 526mel replicate 1). All templates were digested with DpnII (RE1, site GATC) and BfaI (RE2). The 3′ end column says where each primer ends relative to the DpnII site; the classic design ends with the full GATC. Tm was computed with Primer3 (Methods). Non-reading primers and genomic positions are in Supplemental Table S3.

We compared captures (fragment ends with at least one read) after subsampling each library to the depth of the database library. Cis captures are those within 1 Mb of the viewpoint (Table 3). At *EPOR* the database primer largely failed. Only 27% of its reads started with the primer, against 91–93% for the fourCprimeR primer in every library (Figure 3B). The fourCprimeR primer on the same template captured 3.1 times more fragment ends within 1 Mb (354 vs 114; Figure 3A, C), and so did two of the other three fourCprimeR libraries. The exception (888mel, replicate 2; 87 cis captures) had only 26% of its reads on the viewpoint chromosome. At *TP53I3* the two primers differ only in the final C of the GATC site. On the same template at equal depth, the primer that stops one base short captured 29% more fragment ends within 1 Mb (877 vs 681), and both fourCprimeR libraries deep enough to compare captured more (877– 900). At *FGFR4* the database primer captured more fragment ends genome-wide (2,037 vs 312 at 145,108 reads, the depth of the smaller library), but 91% of them lay more than 1 Mb away or on other chromosomes, against 44% for the fourCprimeR primer. Within 1 Mb the two were comparable (184 vs 176 on the same template, and 176–203 across the 3 fourCprimeR libraries deep enough to compare; Figure 3A). The *FGFR4* fourCprimeR primer was the weakest of the three in all four libraries, with 82– 85% of reads starting with the reading primer and the fewest cis captures.

**Table 3.** Captures at equal read depth. Captures are fragment ends with at least one read; cis captures (in parentheses) lie within 1 Mb of the viewpoint. Every library was subsampled to the number of reads under Reads compared, the depth of the database library, or of the smaller library where the fourCprimeR library was shallower (*FGFR4*). Same template is the fourCprimeR library made from the same 4C template as the database library (526mel, replicate 1). All libraries gives the range over the fourCprimeR libraries with at least that many reads, and their number. The last column is the percentage of raw reads that start with the reading primer, for the database and fourCprimeR libraries on the shared template.

| Viewpoint | Reads compared | Database primer: captures (cis) | fourCprimeR, same template: captures (cis) | fourCprimeR, all libraries: captures (cis) | Reads starting with the reading primer, database vs fourCprimeR |
|---|---|---|---|---|---|
| *EPOR* | 3,822 | 246 (114) | 776 (354) | 446–810 (87–395), 4 libraries | 27% vs 93% |
| *TP53I3* | 302,662 | 1,437 (681) | 1,849 (877) | 1,849–2,301 (877–900), 2 libraries | 86% vs 86% |
| *FGFR4* | 145,108 | 2,037 (184) | 312 (176) | 312–416 (176–203), 3 libraries | 89% vs 85% |

Of the three database primer pairs we sequenced, fourCprimeR’s Primer3 limits would have rejected the *EPOR* pair, whose library failed: it exceeds the 5 °C Tm-difference limit (60.9 vs 54.5 °C), and its reading primer’s hairpin (50.1 °C) exceeds even Primer3’s default limit of 47 °C. They would also have rejected the *TP53I3* pair, whose non-reading primer has a 43.4 °C hairpin, although that library worked well. The *FGFR4* pair passes every Primer3 limit. All three non-reading primers lie 84–120 bp from the RE2 end, outside fourCprimeR’s 50 bp window. The fourCprimeR reading primers we used have Tm 51.7–55.5 °C.

## Discussion

fourCprimeR turns 4C-seq design from a per-fragment manual task into one function call, and it designs for several viewpoints together. Choosing one enzyme pair for many viewpoints lets one template serve them all. That saves cells, which matters for patient samples and rare populations, and it saves template preparation time. Because it reads any genome, the tool also serves organisms and assemblies that pre-computed tables do not cover. Even on hg19, which 4cseq_primer_db covers, fourCprimeR covers more promoters and lets users adjust every primer design parameter.

The main design difference from published designs is that the reading primer need not end on the RE1 site. That rule dates from short-read sequencing, when every base before RE1 was a base lost from a 36–50 nt read. With 100–150 nt reads now routine and inexpensive, a few viewpoint bases cost little. Freeing the primer’s 3′ end helps where the classic design fails: Primer3 can tune length and position to meet Tm and dimer limits, and the primer no longer has to end in a palindromic 4-cutter site such as GATC, which can pair with itself at the 3′ end. Genome-wide, 1,209 of the 11,036 promoters that fourCprimeR covered where the database has no primers (11%) needed this freedom. The default `prefer` mode keeps the classic design wherever it passes all constraints, so the flexibility is used only where it is needed, and `force` remains available for short-read runs.

fourCprimeR has limitations. The uniqueness check counts only exact matches of each primer’s 3′-terminal 18 nt. Near matches with one or two mismatches, which can still prime, are not counted, so a BLAST or Bowtie 2 (Langmead and Salzberg 2012) screen of the chosen primers remains advisable. Primer3 must be installed separately.

## Methods

### Software

fourCprimeR was run in R 4.6 with Bioconductor 3.24 (Huber et al. 2015), Primer3 2.6.1 (Untergasser et al. 2012), BSgenome.Hsapiens.UCSC.hg38 and, for the genome-wide comparison, BSgenome.Hsapiens.UCSC.hg19, with default parameters and the genome-wide uniqueness check turned on, unless stated. Primer Tm values for published primers were computed with Primer3’s oligotm under the same salt and oligo conditions (50 mM monovalent, 1.5 mM Mg2+, 0.6 mM dNTP, 50 nM oligo; SantaLucia 1998).

### Package interface

`design4CPrimers()` runs steps 1–4 of the workflow (Figure 1) in one call, and each step is also an exported function. `resolveGenome()` accepts a BSgenome package or object, a genome short name, a FASTA file or a DNAStringSet, and `readROIs()` and `prepareROIs()` read and standardize the ROI table. `findFragmentEnds()` digests the genome in silico for the enzyme pairs in `defaultEnzymePairs()` or for custom pairs built with `makeEnzymePairs()`, which takes recognition sequences or the names of 14 enzymes listed by `knownEnzymes()`: DpnII, MboI and Sau3AI (GATC), Csp6I and CviQI (GTAC), NlaIII (CATG), BfaI (CTAG), MseI (TTAA), MluCI (AATT), HindIII (AAGCTT), EcoRI (GAATTC), BglII (AGATCT), BamHI (GGATCC) and XbaI (TCTAGA). `designPrimers()` runs Primer3, with the reading-primer mode set by `readingPrimerAtRE1` (`prefer`, `force` or `free`). `checkPrimerSpecificity()` matches the 3′ end of each primer (`threePrimeLength`, default 18 nt) against the genome, and `uniqueOnly = TRUE` drops pairs that are not unique. `summarizeEnzymePairs()` tabulates which enzyme pairs serve which ROIs, `selectPrimersToOrder()` chooses the enzyme pair and the primers to order, and `writeResults()` and `writeOrderingFiles()` write the R object, BED files and ordering sheet. The command-line script (`inst/scripts/run_fourCprimeR.R`) takes the same settings as options.

### Web app

The web app is a Shiny front end to fourCprimeR. Users paste or upload ROIs, in the fourCprimeR format or as BED, choose one of seven genome builds (hg38, hs1, mm39, rn7, danRer11, dm6 and ce11) and set the same options as in `design4CPrimers()`. The app shows the enzyme-pair ranking and the primers to order, and offers the ordering sheet, BED files and R object for download. Each run is a separate background R process, so the app stays responsive and serves several users at once. The Docker image, built for amd64 and arm64, contains R, Primer3 and fourCprimeR but no genome: the first time a build is chosen, the app downloads its BSgenome package from Bioconductor into a Docker volume, where it is kept for later runs. Start scripts for Windows, macOS and Linux pull the image, start the container and open the app in the browser, so users need only Docker installed.

### Primer design

Each fragment end is passed to Primer3 as the 4C circle joins it: the RE2-end part, a spacer, then the RE1-end part. The two primers, which point out of the fragment, then form an ordinary Primer3 pair across the spacer, so every Primer3 check (Tm, GC, hairpin, dimers, 3′ end stability) applies to the oligos that are ordered, as in 4Cpd. Primer3 returns up to five pairs per fragment end. In `prefer` mode, Primer3 is first asked for a reading primer whose 3′ end includes the whole RE1 site, and fourCprimeR keeps it only if it meets every Tm, GC and dimer constraint; fragment ends with no such primer are redesigned with the primer anywhere within 35 bp of RE1. The `force` mode keeps only RE1-ending primers and the `free` mode always uses the 35 bp window. Both primers are labeled reading or non-reading by which end holds RE1, and given the TruSeq Read 1 and Read 2 tails used in the two-step PCR of Krijger et al. (2020).

Default distances, fragment-end length, Tm (50/55/65 °C) and maximum Tm difference (5 °C) follow Krijger et al. (2020), and GC content (30–70%) and mononucleotide runs (at most 4 nt) follow Splinter et al. (2012). Hairpin stability is limited to 40 °C, 10 °C below the minimum primer Tm, the rule behind Primer3’s own 47 °C default. All other Primer3 settings are Primer3’s own defaults, except a maximum 3′ end stability of 9 and a 3 bp minimum spacing between the 3′ ends of the returned primers, so that backups differ (Table 1).

Because Primer3 checks each primer only against its own fragment end, the optional uniqueness check, off by default because it scans the whole genome, matches the 3′-terminal 18 nt of every primer exactly against both strands of the genome (alternative-haplotype, unplaced and patch sequences are skipped), with a single Biostrings dictionary search (PDict and countPDict; Pagès et al. 2026) per chromosome. Pairs with a primer that matches more than once are kept but ranked last, or dropped if only unique primers are requested. A fragment end where every pair includes such a primer gets one more Primer3 run, with every 18 nt 3′ end in its two windows that occurs more than once in the genome masked so that no primer can end there; the unique pairs found this way are added to that fragment end.

### Comparison with published primers

We collected viewpoint primers from four 4C-seq studies that list them in full: the *SCN10A* study (mouse, DpnII–Csp6I) (van den Boogaard et al. 2014), the *CFTR* locus study (human, NlaIII with DpnII or Csp6I) (Yang et al. 2016), the *MEF2C* enhancer study (human, DpnII–Csp6I) (D’haene et al. 2019) and the spinocerebellar ataxia enhancer study (human, NlaIII with Csp6I or DpnII) (Ghorbani et al. 2024). Adapter tails and spacers were removed to keep the genomic part. Each primer was located by exact match in hg38, or for mouse in mm10 chr9:119.0–120.0 Mb from the UCSC API. Primers with more than one exact match were excluded. Of the 39 viewpoints with full primer sequences (6 mouse, *SCN10A* locus; 33 human, *CFTR, MEF2C* and spinocerebellar ataxia loci; DpnII–Csp6I, NlaIII–Csp6I and NlaIII–DpnII templates), this removed three whose reading primer matched the genome more than once, leaving 36.

The published viewpoint fragment end was defined from the reading primer: its 3′ end faces RE1, so the fragment end is the one whose RE1 site lies at that end, within 60 bp. When a study did not state the enzyme pair for a viewpoint, all default pairs sharing that RE1 were tested, and the one whose fragment end also contained the non-reading primer was kept. fourCprimeR was then run with the reading primer as the ROI and that enzyme pair. Its primer pairs on the same fragment end were compared with the published primers for exact sequence identity and for overlap, the number of genomic positions the two primers share. The comparison was run in the default prefer mode and repeated in free mode. It was also repeated in prefer mode with Primer3 limits relaxed just enough for every published pair to pass (maximum hairpin Tm 55 °C, GC 28–72.5%, mononucleotide runs up to 5 nt, primer length 18–25 nt, Tm 46.5–65 °C, maximum Tm difference 7 °C), keeping the 35 and 50 bp primer windows. Each published primer pair and fourCprimeR’s top-ranked pair were scored with Primer3 check_primers as ordered (5′→3′), under the default settings and without a template, against the limits in Table 1.

### Gene sets served by one template

TSSs were taken from UCSC RefSeq (refGene, hg19, chr1–22, X and Y). Genes were defined by RefSeq gene symbol (refGene name2), so a gene’s promoters are the distinct TSSs of all its transcripts. An enzyme pair serves a gene if a primer pair’s fragment end, from the RE1 to the RE2 site, lies entirely within 1 kb of one of the gene’s TSSs. Database fragment ends were taken from the RE1 and RE2 coordinates of the six human 4cseq_primer_db tables (hg19). fourCprimeR (default settings with the uniqueness check on, prefer mode, six default enzyme pairs) was run on hg19 with each gene’s TSSs as ROIs, merging TSSs less than 2 kb apart. A set of genes shares a template if one enzyme pair serves all of them. Because there are too many gene pairs and triples to list, they were counted by inclusion–exclusion over the six enzyme pairs. Database designs were checked against fourCprimeR’s defaults by locating both primers in hg19 and running Primer3 (check_primers) with fourCprimeR’s settings file, a Tm of 50–65 °C and a maximum Tm difference of 5 °C. The distance of each database non-reading primer from the RE2 end was measured from the outer end of the RE2 site to the primer’s 5′ end, after locating the primer in hg19 next to the published RE2 coordinate. For promoter coverage, each distinct TSS position counts as one promoter, and fourCprimeR was run on every TSS without a database primer pair. Database coverage counts every published design; coverage under fourCprimeR’s Primer3 limits counts only designs that pass the Primer3 check above. Coverage with RE1-ending reading primers only (force mode) was read from the same run, because prefer mode keeps an RE1-ending reading primer wherever one passes every constraint. For TSSs covered only with RE1-ending designs, fourCprimeR’s fragment ends were matched to database fragment ends of the same enzyme pair (both sites within 10 bp), and every primer was counted for exact matches on both strands of hg19 (chr1–22, X, Y) with Biostrings. A primer pair counts as unique when both primers match only once over their full length; this is less strict than fourCprimeR’s built-in check, which matches only the 3′-terminal 18 nt.

### Cell lines and media

Melanoma cell lines 526mel and 888mel were generous gifts from Prof. Michal Lotem and were cultured in RPMI-1640 (Gibco, cat. #11875093) supplemented with 10% fetal bovine serum (Cytiva, cat. #SV30160.03) and 1% penicillin-streptomycin (Diagnovum, cat. #D910-100ML). Cell cultures were grown in a 5% CO2 humidified incubator at 37 °C. Cultured cells were routinely tested for mycoplasma.

### 4C-seq

4C-seq was performed as described (Krijger et al. 2020) with minor modifications. Briefly, fixed cells were lysed, followed by digestion of chromatin with DpnII (RE1). Following validation of digestion efficiency through gel electrophoresis, the digested fragments were ligated overnight, the crosslinks were reversed using proteinase K incubation, and the DNA was purified by phenol:chloroform:isoamyl alcohol extraction and ethanol precipitation. The 3C templates were further digested with BfaI (RE2), followed by overnight ligation and ethanol precipitation. The PCR conditions for 4C-seq library generation per viewpoint primer set were calibrated, preferring “touchdown PCR” annealing conditions where applicable for increased specificity (Don et al. 1991). For each viewpoint sample, at least four parallel first-step PCR reactions were run to increase the diversity of captures and reduce PCR bias. They were pooled and cleaned with SPRI beads, and 10–20 ng of the first-step product was used in the second PCR step, which added the sequencing indexes. Libraries were sequenced on an Illumina NovaSeq 6000 (single-end 122 nt reads, dual 8 nt indexes) at the Hadassah Medical Center’s Deep-Sequencing Lab.

#### Primers

All libraries used DpnII as RE1 and BfaI as RE2. The fourCprimeR pairs were designed in free mode. The database pairs are the ones 4cseq_primer_db lists for the same fragment ends. All sequenced primer pairs are listed in Supplemental Table S3.

Reads (single-end, 122 nt; two sequencing runs pooled per library) were processed with pipe4C 1.1.5 against hg38 (Bowtie 2; Langmead and Salzberg 2012), counting both blind and non-blind fragment ends, allowing no mismatches in the reading primer, with a 21-fragment window, the 2 strongest fragments excluded from normalization, and at least 1,000 reads per library. We counted captures as fragment ends with at least one read, from pipe4C’s per-fragment read counts, and cis captures as those within 1 Mb of the viewpoint. To compare libraries at equal depth, reads were subsampled without replacement to the depth of the smaller library, and the result averaged over 20 draws. The fraction of reads starting with the reading primer is pipe4C’s count of primer-matched reads divided by the library’s number of raw reads. The share of reads on the viewpoint chromosome is pipe4C’s percentage of mapped reads in cis (fragMappedCisPercCorr). At full depth, these capture counts match those reported by pipe4C.

## Use of AI tools

Claude (Anthropic; model Claude Opus 5.5) was used to help test and fix the package, write the web app, and to edit the manuscript text. The authors reviewed and verified all code, results and text.

## Software availability

fourCprimeR is available from Bioconductor [link once accepted] and, with the source code of the web app, from GitHub (https://github.com/drierlab/fourCprimeR). The web app is available as a Docker image (ghcr.io/drierlab/fourcprimer-web), with start scripts for Windows, macOS and Linux in the repository.

## Acknowledgments

We thank Prof. Michal Lotem for her help with the 526mel and 888mel melanoma cell lines. This work was supported by the Israel Science Foundation grant no. 1049/20 and the European Research Council Horizon 2020 grant 949029.

## References

D’haene E, Bar-Yaacov R, Bariah I, Vantomme L, Van Loo S, Avila Cobos F, Verboom K, Eshel R, Alatawna R, Menten B, et al. 2019. A neuronal enhancer network upstream of MEF2C is compromised in patients with Rett-like characteristics. Hum Mol Genet 28: 818–827.

Don RH, Cox PT, Wainwright BJ, Baker K, Mattick JS. 1991. ‘Touchdown’ PCR to circumvent spurious priming during gene amplification. Nucleic Acids Res 19: 4008.

Ghorbani F, de Boer EN, Fokkens MR, de Boer-Bergsma J, Verschuuren-Bemelmans CC, Wierenga E, Kasaei H, Noordermeer D, Verbeek DS, Westers H, et al. 2024. Identification and copy number variant analysis of enhancer regions of genes causing spinocerebellar ataxia. Int J Mol Sci 25: 11205. doi:10.3390/ijms252011205

Huber W, Carey VJ, Gentleman R, Anders S, Carlson M, Carvalho BS, Bravo HC, Davis S, Gatto L, Girke T, et al. 2015. Orchestrating high-throughput genomic analysis with Bioconductor. Nat Methods 12: 115–121.

Krijger PHL, Geeven G, Bianchi V, Hilvering CRE, de Laat W. 2020. 4C-seq from beginning to end: a detailed protocol for sample preparation and data analysis. Methods 170: 17–32.

Langmead B, Salzberg SL. 2012. Fast gapped-read alignment with Bowtie 2. Nat Methods 9: 357–359.

Lawrence M, Huber W, Pagès H, Aboyoun P, Carlson M, Gentleman R, Morgan MT, Carey VJ. 2013. Software for computing and annotating genomic ranges. PLoS Comput Biol 9: e1003118. doi:10.1371/journal.pcbi.1003118

Pagès H, Aboyoun P, Gentleman R, DebRoy S. 2026. Biostrings: efficient manipulation of biological strings. R package version 2.82.0. doi:10.18129/B9.bioc.Biostrings

SantaLucia J Jr. 1998. A unified view of polymer, dumbbell, and oligonucleotide DNA nearest-neighbor thermodynamics. Proc Natl Acad Sci 95: 1460–1465.

Splinter E, de Wit E, van de Werken HJG, Klous P, de Laat W. 2012. Determining long-range chromatin interactions for selected genomic sites using 4C-seq technology: from fixation to computation. Methods 58: 221–230.

Untergasser A, Cutcutache I, Koressaar T, Ye J, Faircloth BC, Remm M, Rozen SG. 2012. Primer3—new capabilities and interfaces. Nucleic Acids Res 40: e115. doi:10.1093/nar/gks596

van de Werken HJG, Landan G, Holwerda SJB, Hoichman M, Klous P, Chachik R, Splinter E, Valdes-Quezada C, Oz Y, Bouwman BAM, et al. 2012. Robust 4C-seq data analysis to screen for regulatory DNA interactions. Nat Methods 9: 969–972.

van den Boogaard M, Smemo S, Burnicka-Turek O, Arnolds DE, van de Werken HJG, Klous P, McKean D, Muehlschlegel JD, Moosmann J, Toka O, et al. 2014. A common genetic variant within SCN10A modulates cardiac SCN5A expression. J Clin Invest 124: 1844–1852.

Yang R, Kerschner JL, Gosalia N, Neems D, Gorsic LK, Safi A, Crawford GE, Kosak ST, Leir SH, Harris A. 2016. Differential contribution of cis-regulatory elements to higher order chromatin structure and expression of the CFTR locus. Nucleic Acids Res 44: 3082–3094.

