## Supplemental Tables for "fourCprimeR automates 4C-seq primer and restriction enzyme pair design for efficient multi-viewpoint experiments"

### Supplemental Material

| Gene sets | All | Sharing an enzyme pair, database | Sharing an enzyme pair, fourCprimeR | No shared pair in the database: rescued by fourCprimeR | Rescued by fourCprimeR or database primers |
| --- | --- | --- | --- | --- | --- |
| Pairs | 219,566,490 | 136,361,871 (62.1%) | 214,314,693 (97.6%) | 79,334,833 of 83,204,619 (95.3%) | 80,346,940 (96.6%) |
| Triples | $1.534 \times 10^{12}$ | $4.572 \times 10^{11}$ (29.8%) | $1.424 \times 10^{12}$ (92.9%) | $9.768 \times 10^{11}$ of $1.076 \times 10^{12}$ (90.7%) | $1.000 \times 10^{12}$ (92.9%) |

**Supplemental Table S1.** Gene pairs and triples that one 4C template can serve (RefSeq genes, hg19). A set of genes can share a template when one enzyme pair has a primer pair within 1 kb of a promoter of every gene in the set. The analysis includes the 20,956 genes with a 4cseq_primer_db primer pair near one of their promoters. The All column counts every pair or triple of these genes. The next two columns count the sets that share an enzyme pair with database or with fourCprimeR primers. The last two columns take the sets with no shared enzyme pair in the database and count those that share one with fourCprimeR primers, or with primers from either source combined.

| Comparison (34 viewpoints with a fourCprimeR design) | Count |
| --- | --- |
| Reading primer identical | 4 |
| Reading primer overlapping by ≥ 15 nt (incl. identical) | 29 |

**Supplemental Table S2.** fourCprimeR designs (default prefer mode) compared with primers from four published 4C-seq studies (van den Boogaard et al. 2014; Yang et al. 2016; D'haene et al. 2019; Ghorbani et al. 2024). Counts are viewpoints, out of the 34 for which fourCprimeR designed primers; a viewpoint counts when any of its fourCprimeR primer pairs matches. Overlap is the number of genomic positions covered by both a fourCprimeR primer and the published primer.

| Viewpoint | Source | Reading primer | Non-reading primer | Tm reading / non-reading (°C) | Fragment end (hg38) |
| --- | --- | --- | --- | --- | --- |
| *EPOR* | fourCprimeR | TTCTTTGTAGAGATGGGATC | TTTGGAATGTTCGCTATGTG | 51.7 / 54.3 | chr19:11,384,569–11,384,918 |
| *EPOR* | database | GCGCCTCTAAGTGGCAGATC | GAGAGCAAAGGTAAGGATGA | 60.9 / 54.5 | chr19:11,384,019–11,384,351 (RE1 site 567 bp from the fourCprimeR one) |
| *FGFR4* | fourCprimeR | GTAATGCTGTAAGGAGTGGG | GCAGAGTGTTGGAATGTTCT | 55.5 / 56.0 | chr5:177,088,775–177,089,111 |
| *FGFR4* | database | TGCTGTAAGGAGTGGGGATC | TTCCTTGTCTCTGTCTCTCT | 58.8 / 54.8 | same fragment end |
| *TP53I3* | fourCprimeR | GGAGTGTGATTTGCCTGAT | CTTGACAGAAAGTGCGATTC | 55.2 / 55.0 | chr2:24,084,652–24,085,027 |
| *TP53I3* | database | GGAGTGTGATTTGCCTGATC | CCCTTTAAAACGCAAAGTTA | 56.5 / 52.3 | same fragment end |

**Supplemental Table S3.** Primer pairs used for 4C-seq (5′→3′, without adapter tails; DpnII–BfaI templates, hg38). The fourCprimeR pairs were designed in free mode; the database pairs are those 4cseq_primer_db lists for the same viewpoints. Tm was computed with Primer3 (Methods). Fragment end is the genomic interval from the RE1 site to the RE2 site, both sites included.
